# Unfolded Protein Response signalling promotes the proteasomal degradation of deglycosylated forms of the misfolding HFE-C282Y protein

**DOI:** 10.64898/2026.12.17.774900

**Authors:** Louise A. Foley, John V. Fleming

## Abstract

The ubiquitously expressed membrane glycoprotein HFE is a key iron regulatory protein that competitively binds to the Type 1 transferrin receptor (TfR1) to inhibit the cellular uptake of iron loaded holo-transferrin. Trafficking to the cell surface requires interactions with the β2 microglobulin protein and a misfolding HFE-C282Y variant that is unable to form the heterodimer, is retained in the endoplasmic reticulum (ER). Here we show that unfolded protein response (UPR) signalling is associated with increased detection of deglycosylated forms of the protein in transfected HEK293T cells. Although these deglycosylated variants are preferentially targetted for proteasomal degradation, we noted that glycosylation deficient mutants were not. This suggested that proteasomal degradation is actively linked to the processes of deglycosylation and retrotranslocation, and we demonstrate that steady state levels of HFE-C282Y were increases by selective inhibition of PNGase or through use of a mutant form of p97. Therefore, while the misfolding HFE-C282Y protein is less stable than the wild-type protein, our study suggests that deglycosylated forms of the mutant are the preferred substrate for proteasomal degradation compared to the fully glycosylated protein.

## INTRODUCTION

The function of most proteins is dependent on their three-dimensional structure, which in turn relies on the correct folding of the polypeptide chain and the cellular environment. Changes in the primary polypeptide sequence can alter the folding process and give rise to protein misfolding. Over recent years therefore, protein misfolding and its pathogenic impact in a growing number of human diseases, has become an increasingly important issue (1) (2).

Type 1 hereditary hemochromatosis (hereafter referred to as HH) is an example of such a disease. It is caused by mutation of the HFE membrane protein that normally forms a heterodimeric complex with β2m and is homologous to MHC class 1 molecules (3). The HH type 1 pathology is caused by a single base-pair mutation that results in a C282Y substitution. This disrupts a structurally important disulfide bond, leading to protein misfolding, lack of β2m association and failure to traffic to the cell surface. The C282Y substitution and *HFE*^−/−^ phenotypes are similar, confirming that the C282Y mutant has a loss-of-function phenotype (4). A second HFE mutation converts amino acid 63 from histidine to aspartic acid. This mutant is capable of β2m interaction and transport to the cell surface however similar to HFE-C282Y, it is unable to regulate iron homeostasis (3, 5).

The function of HFE is dependent on its cell-surface expression (6, 7). HFE acts by interacting with the TfR1 at the cell surface and decreasing the affinity of the receptor for holo-transferrin. In recent years, it has emerged that HFE also interacts with the TfR2 at the cell surface in the presence of high levels of diferric transferrin and the resulting complex regulates genes involved in systemic iron metabolism (8). Lack of β2m association reduces cell surface HFE expression dramatically (3) and the C282Y mutant that fails to undergo late Golgi processing (9) is retained in the ER where it activates an Unfolded Protein Response (UPR) (9). The UPR is an evolutionarily conserved ER–to-nucleus signalling response to perturbation within the ER and it involves the up-regulation of genes such as BiP, a chaperone protein that facilitates the trafficking of proteins from the ER to the Golgi, and transcription factors such as XBP1 and ATF6, which sensitise cells to ER stresses (10). As well as being activated by misfolding proteins, the UPR can be genetically or pharmacologically manipulated. For instance, UPR signalling can be inhibited genetically using dominant negative forms of XBP1 or ATF6 that block the upregulation of UPR-responsive genes (11). Conversely, ER stress can be ameliorated by over-expressing constitutively active forms of XBP1 (sXBP1) and ATF6 (nATF6) (12, 13). Pharmacologically, a range of drugs are commercially available to induce the UPR and these have become useful tools in our understanding of the cellular response to UPR (14).

Translocated proteins in the ER undergo modifications such as N-glycosylation to support their maturation (15). N-glycosidic links promote proper folding by the so-called calnexin-calreticulin cycle. When two of the terminal glucose residues of the glycan have been trimmed by glucosidase 1 and glucosidase 2, the glycoprotein binds to calnexin and calreticulin, which are ER-resident chaperone proteins that promote folding and maturation. When the remaining third glucose residue is trimmed by glucosidase 2 the complex dissociates. This step prevents reassociation with calnexin or calreticulin. If the glycoprotein is still not correctly folded however the protein is re-glucosylated, reassociates with the chaperones and the cycle is repeated until the protein is either folded or degraded. The cycle serves to prevent fruitless folding attempts but if a protein has exhausted its chance to mature, further trimming can trigger its destruction (16). Wild-type HFE becomes N-glycosylated during transport to the cell surface at three sites; N110, N130 and N234 (17). Studies have shown that glycosylation plays a vital role in the localization and function of HFE. Deglycosylation of HFE results in ER retention, loss of β2m interaction and an increase in transferrin binding (17). Given the implications of loss of HFE functional activity on iron metabolism, it is important to understand the processing and regulation of HFE glycoprotein quality control. Despite these recent studies to characterize the role of glycosylation for the wild-type protein (17), the glycosylation status of the mutant forms of HFE and the role it may play in protein expression, remains poorly understood.

While glycosylation is now well recognized to promote the correct folding of proteins, studies suggest that UPR signalling promotes deglycosylation and proteasomal degradation of glycoprotein substrates (18). While there are reports that glycosylated proteins can be proteasomally degraded (19), it is widely believed that proteins become deglycosylated prior to degradation and that the trimming of glycosylated residues acts as a signal for substrate recognition (20). UPR signalling upregulates a number of proteins involved in the processing and turnover of glycoproteins (21) and several glycoproteins have been shown to undergo deglycosylation prior to proteasomal degradation, including MHC class 1 molecules (22, 23). While it has been confirmed that HFE-C282Y undergoes accelerated proteasomal degradation (9) compared to the wild-type protein, the influence of HFE-C282Y glycosylation status on its degradation remains unknown.

Here, we describe differential carbohydrate processing between the wild type HFE protein and the C282Y mutant. Western blot analysis suggests that the C282Y mutant undergoes trimming of its carbohydrate moiety. Furthermore, activation of the UPR pharmacologically promotes the deglycosylation of the mutant protein. We show that inhibition of the proteasome results in the accumulation of deglycosylated HFE-C282Y. Deglycosylation of HFE-C282Y in response to UPR signalling may therefore convert the protein into a preferred substrate for proteasomal degradation.

## MATERIALS AND METHODS

Unless otherwise stated all reagents were purchased from Sigma Aldrich (Dublin, Ireland).

### Antibodies

Antibodies used for immunoblotting include anti-HA (sc-805) from Santa Cruz Biotechnology Inc. (CA, USA) or anti-HA (MMS-101P) from Covance (NJ, USA). Anti-FLAG (M2) (F9291) and β-actin (A5441) were from Sigma Aldrich (Dublin, Ireland). Anti-BiP (#3177) antibodies were from Cell Signalling Technology (Boston, USA).

### Plasmid DNA constructs

The pEP7-HFE-HA and pep7-β2microglobulin-FL plasmids expressing HA-tagged and FLAG-tagged proteins respectivelym were described previously (17). The plasmid encoding the spliced and dominant negative forms of XBP1 were described previously (9, 11). The coding sequence for p97 was PCR amplified from a human testes cDNA library using sense; 5’tcagatctcgacctcaagcttttgatggcttctgagccgattcaaaa and antisense; 5’atcgtctttctagtccgtcgacgcatacaggtcatcatcattgtc primers and cloned into the HindIII/ SalI sites of pep7-FL.

Site-directed mutagenesis was performed using the Quickchange site directed mutagenesis protocol and all mutants were confirmed by sequencing. In each case, the sense primers described below were used in combination with complementary anti-sense primers. The pEP7-HFE-HA vector was used as a template to mutate Histidine residue 63 to Aspartic acid (H63D). Sense primers for the H63D mutant were: 5’ttcgtgttctatgatgatgagagtcgccgtgtg. The pEP7-HFE-C282Y-HA has been described previously (17). Primers that were used previously to generate glycosylation site mutations (asparagine to alanine) in the pEP7-HFE-HA were used again to create N110A/ N130A and N234A mutations in the pEP7-HFE-C282Y-HA coding sequence (single, double and triple site mutants) as previously (17). To generate the asparagine to aspartic acid mutations at the same sites, the pEP7-C282Y-HA plasmid was used as template to sequentially introduce N110D/ N130D/ N234D mutations and the following sense primers were used respectively; 5’attatggaaaatcacgaccacagcaaggagtcc; 5’gaaatgcaagaagacgacagtaccgagggctac; 5’ aactactacccccaggacatcaccatgaagtgg. The E305Q and E578Q mutations were sequentially introduced into the pEP7-p97-FL plasmid using the following sense primers respectively; 5’atcatcttcattgatcagctagatgccatcgct; 5’gtgctattctttgatcagctggattcgattgcc

### Cell culture

HEK293T cells were maintained in Dulbecco’s Modified Eagles Medium (DMEM) supplemented with 10% FBS and 1% penicillin/streptomycin in a humidified incubator at 37°C with 5% CO_2_. Cells were incubated in the absence and presence of pharmacological agents purchased from Calbiochem (lactacystin, Z-VAD-fmk) and Sigma (MG132, tunicamycin, thapsigargin, DTT) at the indicated concentrations and times. When appropriate, dimethyl sulfoxide (DMSO) was used as a control.

### Lipofectamine transfections

For overexpression studies, HEK293T cells were transiently transfected using lipofectamine 2000 (Invitrogen). Cells were seeded in 24 well plates coated with 0.01% 70-150 kDa poly-l-lysine solution (Sigma Aldrich, Dublin, Ireland) so that they reached a confluency of 60-70%. Five-seven hour later cells were transfected with 0.3µg of test or empty vector (−ve) plasmid and 1µl of lipoectamine. Opti-MEM (Gibco) was used to dilute both DNA and lipofectamine. The plasmid transfection mix was prepared as per manufacturer’s protocol except with the above decreased DNA/lipofectamine ratios. The transfections were allowed to proceed for 36 hours. For biotinylation experiments performed on 6-well plates, the final DNA/lipofectamine ratio was increased to 1:3.

### Western Blot analysis

Western blotting was carried out as previously described (17). Whole cell lysates were prepared by scraping cells in the incubation medium, pelleting the cells and solubilising in RIPA lysis buffer (0.1% SDS, 0.25% sodium deoxycholate, 1% Triton X-100, 2mM EDTA, 150mM NaCl, 20mM Tris pH 7.5) supplemented with complete protease inhibitor tablet (Roche Applied Science) and phosphatase inhibitors (1mM Na_3_VO_4_ and 10mM NaF). Cells were lysed on ice for 20-30 minutes, sonicated and centrifuged at 13,200 rpm for fifteen minutes at 4°C to remove cell debris. Protein concentrations were determined by BCA assay (Thermo Scientific). Lysates were denatured by addition of 5x SDS loading buffer (50% glycerol (v/v), 1% SDS, 50mM Tris-HCl pH 6.8, 0.01% bromophenol blue (w/v)). Proteins were resolved on 10% denaturing SDS-polyacrylamide gel electrophoresis (SDS-PAGE) and transferred to nitrocellulose membrane at 300mAmps for two hours. Following transfer, membranes were blocked for 1 hour at room temperature in Marvel milk/PBS-T (Tween 0.1% (v/v)) before incubating with the appropriate antibodies. Primary antibodies were prepared in 1% milk/PBS-T except for phospho-JNK (5% Bovine Serum Albumin (BSA)/TBS-T) and phospho-p38 (5% milk/TBS-T). Membranes were developed using Odyssey Infrared Images system and Odyssey software (version 2.1.12, Li-Cor Biosciences, USA). Densitometric analysis was carried out using the same Odyssey software.

### Subcellular fractionation

Thirty-six hours post-transfection on a 24-well plate, cells were resuspended in 100µl of fractionation buffer (50mM Tris-HCl, 100mM NaCl, 10mM MgCl_2_, 1mM DTT and Complete protease inhibitors) and frozen at −80°C overnight. The following day samples were freeze-thawed ten times and sonicated gently. Samples were fractionated by ultracentrifugation at 100,000rpm for 1 hour at 4°C in a RM130 rotor in a Beckmann benchtop ultracentrifuge. The cytosol (supernatant) was removed to a fresh tube and the membrane fraction (pellet) was resuspended in 30µl of laemmli buffer.

### PNGase F and Endo H digestion

For *in vitro* deglycosylation experiments, HEK293T cells expressing wild-type and mutant HFE (HFE-C282Y) were lysed in RIPA buffer. HA-tagged proteins were immunoprecipitated using a 1:500 dilution of mouse monoclonal α-HA (Covance) and 20µl of Protein G agarose (Millipore) overnight. Immunoprecipitates were recovered by centrifugation and washed three times in RIPA buffer. Immunoprecipitated proteins were boiled for ten minutes in the presence of glycoprotein denaturing buffer (New England Biolabs, Hitchin, UK). Samples were then incubated at 37°C for one hour with 2µl PNGase F and 10% NP-40 (or Endo H and G5 buffer) according to the manufacturer’s protocol (New England Biolabs). Samples were denatured by boiling in 5x SDS loading buffer for five minutes and fractionated on 10% polyacrylamide gels before transfer and western blotting.

### Statistical analysis

Statistical analysis was performed using Student’s *t*-test to evaluate the difference between control and experimental groups. Significance was defined at the level of p<0.05 (*), p<0.01 (**) and p<0.001 (***). The results are expressed as mean ± SEM. All immunoblots shown are representative of at least three independent experiments.

## RESULTS

### Multiple isoforms of HFE can be detected following SDS-PAGE

In cell transfection experiments, wild-type HFE (HFE-WT) is frequently observed to fractionate in the form of multiple bands. This can be seen in lane 2 of Fig. 1A, where lysates from transfected HEK293T cells were fractionated by SDS-PAGE. Although the majority of the HFE-WT runs in a single band, both higher and lower molecular weight banding could also be detected (indicated by the square brackets “H” and “L” respectively). The lower molecular weight “L” band could also be detected in lysates from cells expressing a mutant form of the protein (HFE-C282Y). Over 4 independent experiments, the lower molecular weight banding was detected at greater levels in the HFE-C282Y lysates compared to those for HFE-WT (Fig.1B). 17± 0.6% of the wild-type protein was in the form of the higher molecular weight band but was barely detectable in the lysates of HFE-C282Y expressing cells (Fig.1C).

**Figure 1:**
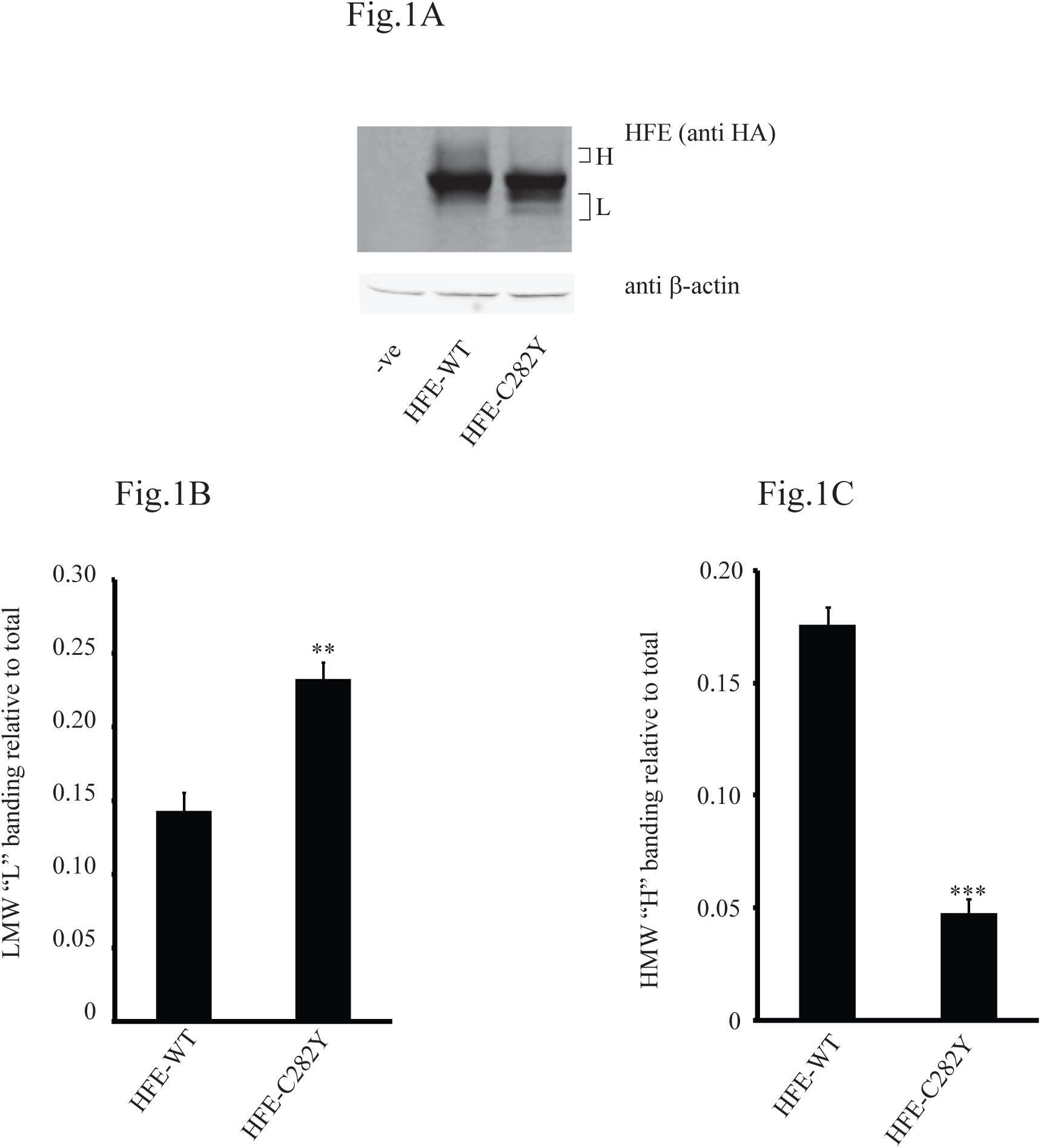
Expression of wild-type and mutant HFE in HEK293T cells. **A)** Western blot analysis of wild-type HFE (HFE-WT) and a mutant form of HFE (HFE-C282Y) in HEK293T cells. Higher and lower molecular weight banding is indicated by the square brackets “H” and “L” respectively. Protein expression in the lysates of transfected cells was detected by immuno-blotting with an anti-HA antibody. −ve refers to cells transfected with the pEP7-FL empty vector. f-actin is shown as a loading control. **B)** Quantitation oft he lower molecular weight banding relative to the total protein in wild-type and C282Y-expressing cells. **C)** Quantitation oft he higher molecular weight banding relative to the total protein in wild-type and C282Y-expressing cells (mean +/−SEM, n=4).

### Higher molecular weight HFE isoforms are EndoH-resistant

Rhodes et al (24) and de Almeida et al (11) have previously described higher molecular weight forms of HFE that are endoglycosidase H (Endo H) resistant and PNGase F sensitive in their respective cell models, and are therefore indicative of glycoprotein that has folded and successfully exited the ER. In many respects these previously reported high molecular weight bands appeared similar to our “H” banding and might explain why we didn’t detect them to any appreciable degree for HFE-C282Y that is retained in the ER. To confirm this, HFE-WT transfected cells were incubated overnight in the absence or presence of tunicamycin that inhibits glycosylation of newly synthesized glycoproteins (25). Comparison of HFE and tunicamycin-treated HFE showed that tunicamycin treatment markedly reduced the higher molecular weight banding, indicating that it is likely to be dependent on glycosylation (Fig. 2A). Further confirmation of this was achieved by immunoprecipitation of HFE-WT from transfected cell lysates and treatment of the precipitated protein with EndoH. As can be seen in Fig.2B, part of the higher molecular weight banding was resistant to EndoH treatment, indicating that at least some of these bands reflect post ER processing of glycosylated HFE.

**Figure 2:**
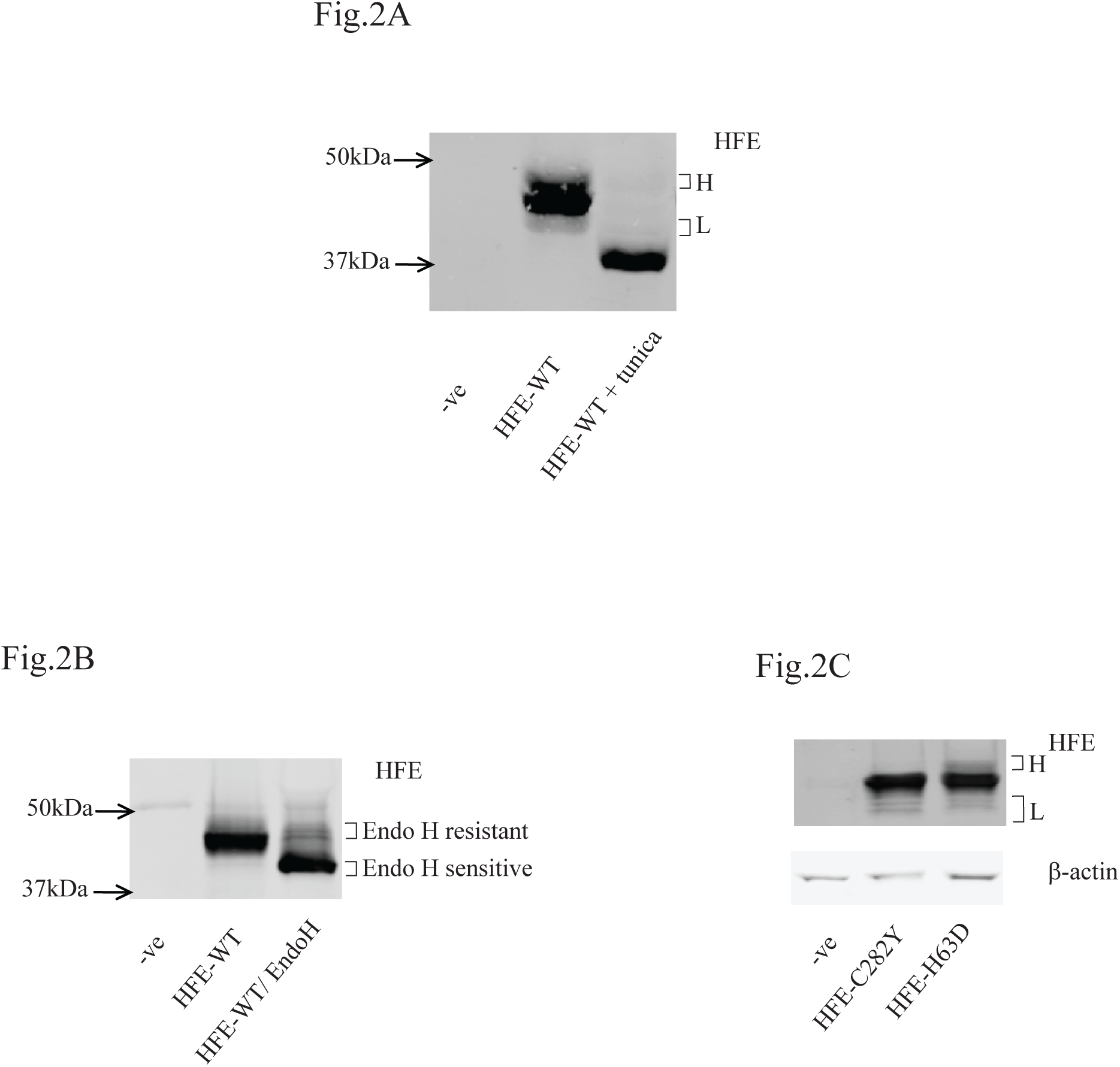
Higher molecular weight HFE isoforms are Endo-H resistant. **A)** Western blot analysis of HFE-WT transfected HEK293T cells. Cells were treated for sixteen hours in the absence and presence of 2µg/ml tunicamycin (tunica) before harvesting. **B)** HEK293T cells were transfected to express either pEP7-FL empty vector or HFE-WT. After thirty-six hours, lysates were immunoprecipitated using an anti-HA antibody overnight. Following washing, HFE-WT immunoprecipitates were incubated in the absence or presence of endoglycosidase H for two hours. Digestion products were analysed for HA-tagged protein expression in anti-HA immunoblots. **C)** HEK293T cells were transfected to express HFE-C282Y or HFE-H63D as indicated. Higher and lower molecular weight banding is indicated by the square brackets “H” and “L” respectively. β-actin is shown as a loading control. Whole cell lysates were analyzed for HA-tagged protein expression in anti-HA immunoblots.

As a final confirmation that the higher molecular weight banding pattern is representative of glycosylated HFE, with further maturation occurring in the Golgi, HEK293T cells were transfected to express either HFE-C282Y or a second hemochromatosis variant, HFE-H63D. Given that HFE-H63D is known to transit the golgi while being transported to the cell surface, we would anticipate that this form of the protein would accumulate the higher molecular weight “H” band also. As can be seen in Fig.2C, and in contrast to HFE-C282Y, cell expressing the HFE-H63D mutant demonstrated an accumulation of the higher molecular weight banding, (Fig. 2C). We postulated therefore that the relative absence of the higher molecular weight banding for the HFE-C282Y protein is indeed a function of its ER retention.

### Lower molecular weight HFE isoforms are indicative of deglycosylated or partially glycosylated forms of the protein

We next considered the molecular basis for the lower molecular weight “L” banding that was detectable at elevated levels for the HFE-C282Y protein. We hypothesized that these too might represent different glycosylated forms of the protein and incubated HFE-C282Y expressing cells in the absence and presence of tunicamycin for sixteen hours. This treatment markedly reduced the lower molecular weight “L” banding, indicating that they too are likely to be dependent on glycosylation (Fig 3A).

**Figure 3:**
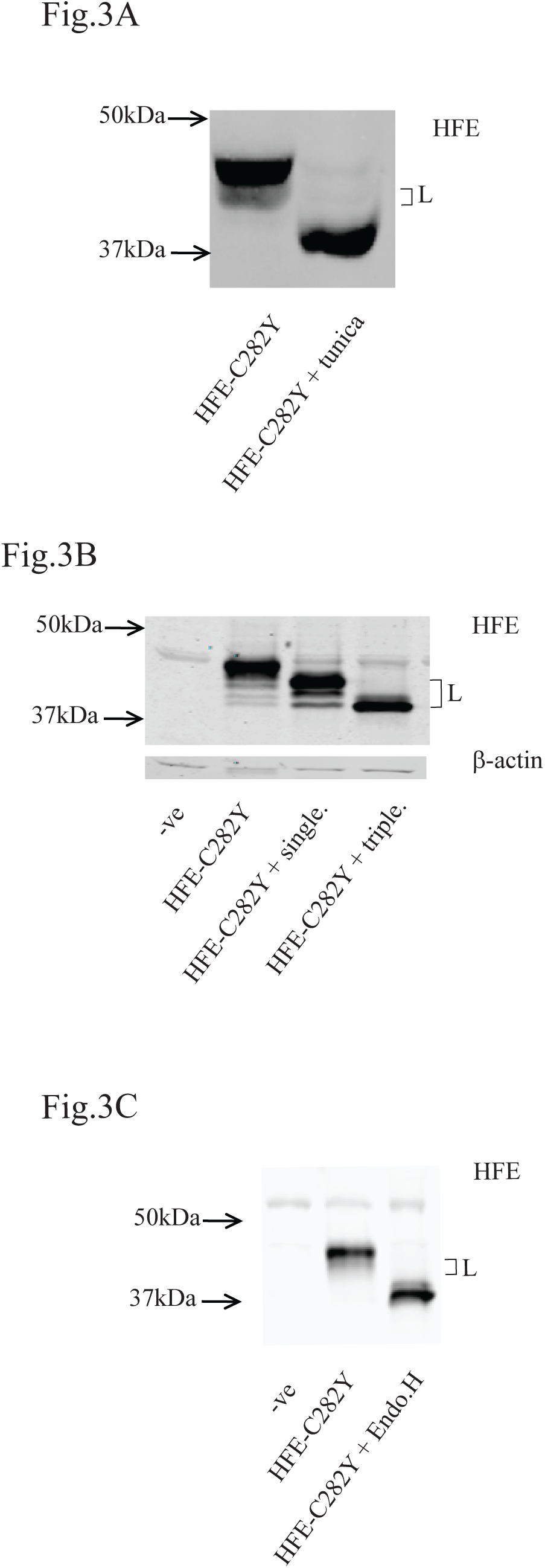
Lower molecular weight banding of HFE-C282Y is representative of deglycosylation. **A)** Western blot analysis of HFE-C282Y transfected HEK293T cells. Cells were treated for sixteen hours in the absence and presence of 2µg/ml tunicamycin (tunica) before harvesting. **B)** HEK293T cells were transfected to express HFE-C282Y, HFE-C282Y single (N110A) or HFE-C282Y triple (N110A/ N130A/ N234A) glycosylation mutants. Forty-eight hours after transfection whole cell lysates were analyzed for HA tagged protein expression in anti-HA immunoblots. Protein loading was monitored by anti-B actin immunoblots. **C)** HEK293T cells were transfected to express either pEP7-FL empty vector or HFE-C282Y. After thirty-six hours, lysates were immunoprecipitated using an anti-HA antibody overnight. HFE-C282Y immuno-precipitates were incubated in the absence or presence of Endoglycosidase H for two hours. Digestion products were analysed for HA-tagged protein expression in anti-HA immunoblots.

Given that wild type HFE is known to be independently glycosylated at three different asparagine residues, we hypothesized that the “L” banding might in fact represent various unglycosylated, monoglycosylated or diglycosylated forms of the protein. In order to test this, we transfected HEK293T cells to express HFE-C282Y alongside single or triple glycosylation-deficient mutant forms of HFE-C282Y. Lysates were analysed by western blotting. As can be seen in Fig. 3B, expression of these mutant proteins did indeed generate bands that were similar in size to those of the “L” banding.

As a third method to show that these lower molecular weight forms of HFE-C282Y represent partially or fully deglycosylated forms of the protein, HFE-C282Y was immunoprecipitated and incubated with Endo H. Consistent with our hypothesis, Endo H digestion led to the loss of the partially glycosylated forms of the protein represented by a shift to a lower molecular weight form of the protein (Fig.3C). We conclude that the lower molecular weight fractionation pattern associate primarily with HFE-C282Y is indicative of deglycosylated or partially deglycosylated forms of the protein.

### UPR signalling leads to accumulation of deglycosylated and partially glycosylated forms of HFE-C282Y

Expression of the HFE-C282Y mutant is known to induce the UPR, which in turn has been shown to decrease the steady state expression of HFE-C282Y (11). UPR signalling is also known to increase the expression of enzymes involved in the processing and degradation of glycoproteins, and we wondered whether appearance of the lower molecular weight forms of HFE-C282Ycould be pharmacologically regulated. To test this, we incubated cells transfected to express HFE-C282Y in the presence and absence of the pharmacological UPR inducers thapsigargin (thaps) and DTT that respectively causes ER Ca^2+^ depletion by inhibiting the Sarco/Endoplasmic Reticulum Ca^2+^ ATPase and by disrupting di-sulphide bridges (26). UPR induction was confirmed by increased levels of the ER stress marker BiP (Fig.4A). HFE-C282Y expression increased the levels of BiP compared to the negative control with a further increase seen in response to drug treatment. Drug treatment led to increases in the lower molecular weight forms of the protein (Fig. 4A). This data suggests UPR signalling might be promoting the deglycosylation of HFE-C282Y, possibly in advance of degradation.

**Figure 4:**
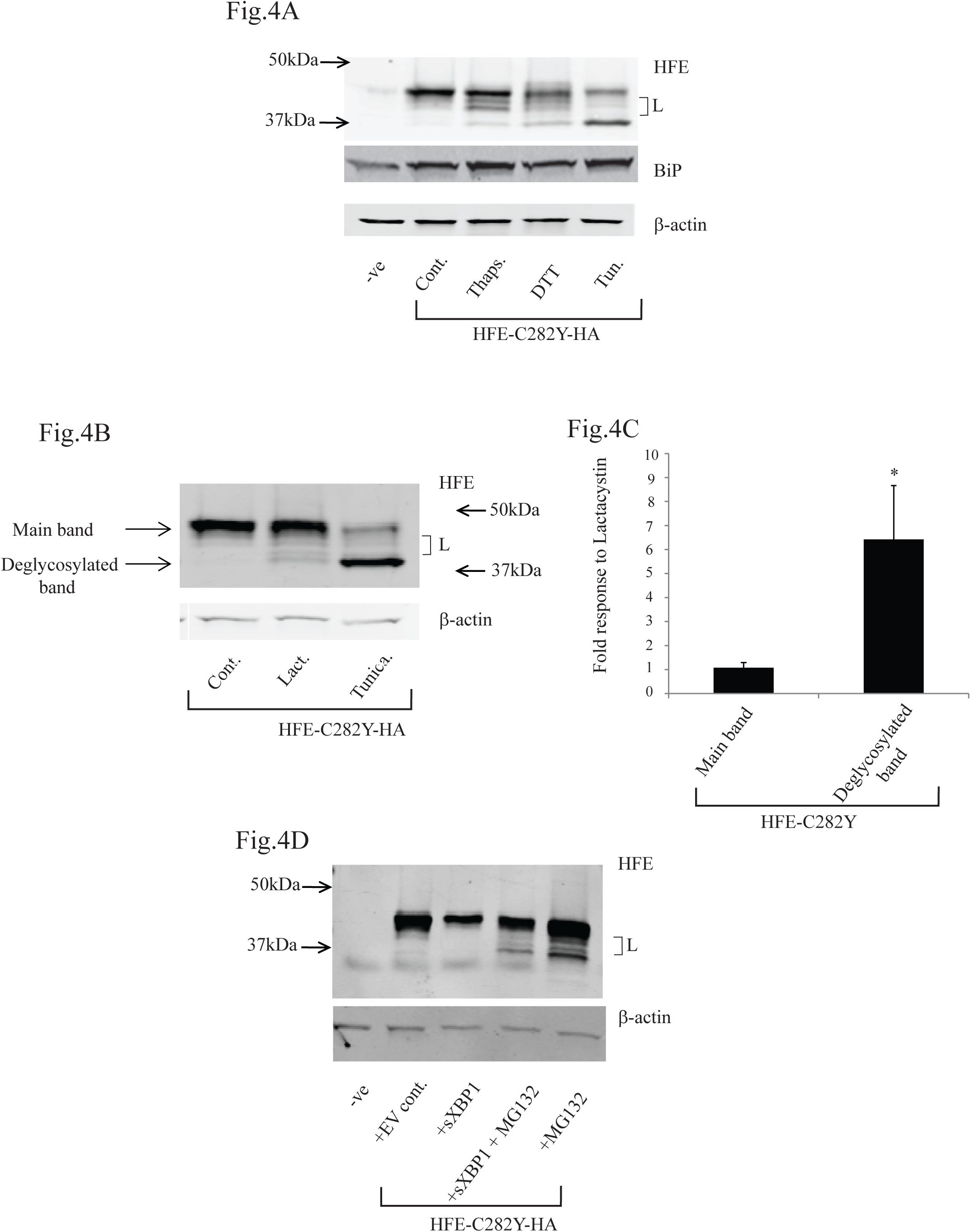
UPR signalling leads to the deglycosylation of HFE-C282Y. **A)** HEK293T cells were transfected with HFE-C282Y expression plasmid. Twenty-four hours later cells were treated in the absence and presence of 2μg/ml tunicamycin, 3μM thapsigargin (thaps.) and 1μM DTT and cultured for a further sixteen hours. BiP and HA-tagged protein expression was analysed by immunoblotting. β-actin is shown as a loading control. **B)** HEK293T cells were transfected to express HFE-C282Y and incubated in the presence or absence of 10μM lactacystin (Lact.) and 2μg/ml tunicamycin for sixteen hours before harvesting at thirty-six hours transfection. The accumulation of lower molecular weight deglycosylated HFE-C282Y is denoted by “L”. HA-tagged protein expression was analyzed in anti-HA immunoblots. β-actin is shown as a loading control. **C)** Graph of fold change in the main and deglycosylated band of HFE-C282Y normalized for β-actin expression levels in response to lactacystin treatment (mean +/− SEM, n=4). **D)** HEK293T cells were transfected to express HFE-C282Y with either pEP7-FL empty vector or sXBP1. Twenty-four hours post-transfection, cells were treated in the absence or presence of 10μM MG132 and cultured for a further sixteen hours before harvesting. HA-tagged protein expression was analyzed in anti-HA immunoblots. β-actin is shown as a loading control

### Deglycosylated and partially glycosylated HFE-C282Y isoforms are preferentially targeted for proteasomal degradation

N-linked glycoproteins such as TCRα that can misfold are extracted from the ER to the cytosol, where they undergo deglycosylation by PNGase prior to proteasomal degradation (27). We wondered therefore if the occurrence of deglycosylated forms of HFE-C282Y observed was in any way associated with its proteasomal degradation, however, the molecular events associated with degradation of HFE-C282Y have not yet been fully characterized. To examine this we incubated HFE-C282Y expressing cells in the presence and absence of the proteasome inhibitor lactacystin. As can be seen in Fig. 4B and 4C, this treatment did not greatly increase the steady state expression of the main HFE-C282Y band (1.1+/−0.2 fold), however the greatest proportional increases were observed for the lower molecular weight banding (6.4+/−2.2 fold), suggesting they are the preferred substrates for proteasomal degradation. Similar expression patterns have been observed for other glycoproteins. Inhibition of proteasome activity led to the accumulation of lower molecular weight tyrosinase protein. The size of this band did not change when treated with PNGase F, demonstrating that it represented the deglycosylated form (28). Incubation of HFE-C282Y transfected cells for sixteen hours with tunicamycin confirmed that the lower molecular weight bands accumulating with lactacystin treatment correspond to deglycosylated or partially glycosylated forms of the protein (Fig. 4B).

To independently confirm that UPR-induced decreases in HFE-C282Y levels are associated with its proteasomal degradation, we co-transfected HEK293T cells to express HFE-C282Y and spliced XBP1 (sXBP1). sXBP1 is translated as an active transcription factor that translocates to the nucleus and upregulates a number of UPR-related genes and can be used to genetically induce the UPR without any ER stress (11). As can be seen in Fig. 4D, sXBP1 co-expression led to a decrease in HFE-C282Y protein levels and although the lower molecular weight banding was not immediately apparent, incubating these transfected cells with the proteasome inhibitor MG132 nevertheless led to their accumulation. (Fig. 4D).

### Glycosylation-deficient HFE-C282Y mutants are insensitive to proteasome inhibition and UPR activation

Having observed that deglycosylated HFE-C282Y is a proteasomal substrate, we next wondered whether glycosylation deficient mutant forms of HFE-C282Y were also sensitive to proteasomal degradation. PNGase converts the asparagine residue that carries the oligosaccharide to an aspartate upon hydrolysis of the glycoamide bond. The removal of an N-linked glycan therefore introduces an additional negative charge into the protein and it is then destroyed by proteasomal proteolysis (27). Thus we wondered if the charge on a protein affects the efficiency in which it is degraded. Using site-directed mutagenesis we created a NNN110/130/234DDD triple mutant as well as a NNN110/130/234AAA triple mutant.

Given that our results in Figure 4 indicated that UPR signalling promotes the deglycosylation of HFE-C282Y and deglycosylated forms of HFE-C282Y are the proteasomal target, we expected to see a decrease in the levels of our triple glycosylation mutants in response to UPR signalling. Conversely, in the presence of proteasome inhibitors, we would expect glycosylation-deficient forms of the protein to increase. To determine if these combined mutations altered the levels of HFE-C282Y in response to proteasome inhibition and UPR activation, we transfected cells to express either HFE-C282Y, HFE-C282Y triple AAA mutant (Fig.5A) and HFE-C282Y triple DDD mutant (Fig. 5B) and treated these in the absence and presence of either MG132 or thapsigargin. As can be seen in the figure, both drug treatments resulted in the accumulation of the lower molecular weight deglycosylated forms of HFE-C282Y. However, treatment of triple A and triple D glycosylation mutant-expressing cells with either thapsigargin or MG132 did not alter steady state expression relative to the control untreated cells. The data suggests that degradation of HFE-C282Y during UPR signalling might be linked to its deglycosylation as opposed to glycosylation deficiency per se and that the active process of deglycosylation might act as a recognition signal for degradation.

**Figure 5:**
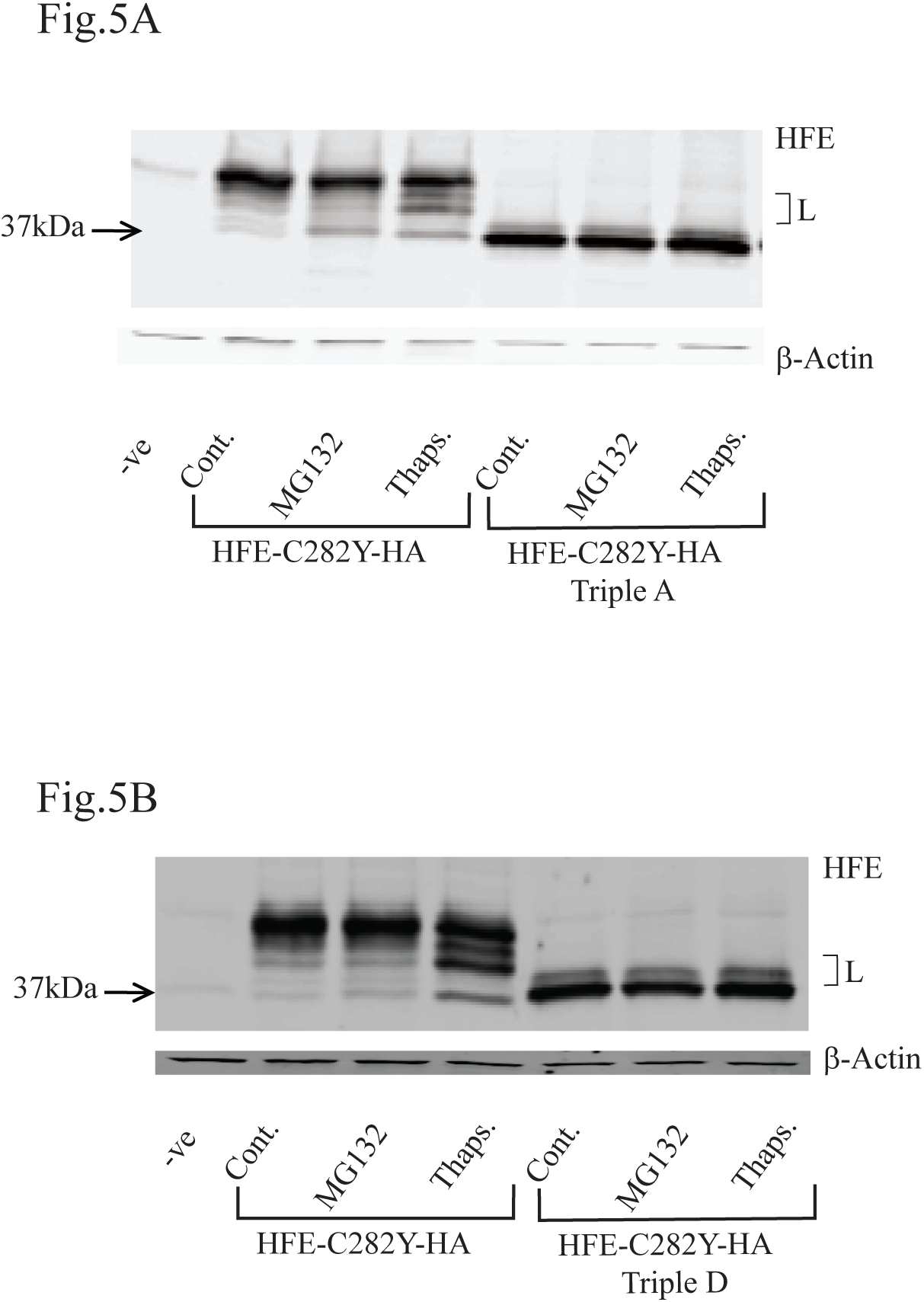
HFE-C282Y triple glycosylation mutants are insensitive to proteasome inhibition and UPR activation. HEK293T cells were transfected to express HFE-C282Y and either **A)** HFE-C282Y triple A mutant or **B)** HFE-C282Y triple D mutant. Transfected cells were treated in the absence and presence of 1OµM MG132 or 3µM thapsigargin for six hours. HA-tagged protein expression was analyzed in anti-HA immunoblots. β-actin is shown as a loading control.

### Inhibition of PNGase increases the steady state expression of HFE-C282Y

If the deglycosylation of HFE-C282Y is linked to its degradation then we would anticipate that inhibiting the enzyme involved in deglycosylation (PNGase) would increase the levels of HFE-C282Y. In order to inhibit the activity of PNGase, we used Z-VAD-fmk, which blocks the removal of N-glycans by PNGase by covalent modification of the PNGase active site cysteine (29). HEK293T cells were transfected to express HFE-C282Y and treated in the absence or presence of Z-VAD-fmk for twenty-four hours. As can be seen in Fig 6A, western blot analysis showed that inhibition of deglycosylation resulted in a 1.94+/−0.4 fold increase (mean+/−SEM, n=5) in the levels of glycosylated HFE-C282Y. This data provides further evidence to suggest that HFE-C282Y degradation is dependent on deglycosylation.

**Figure 6:**
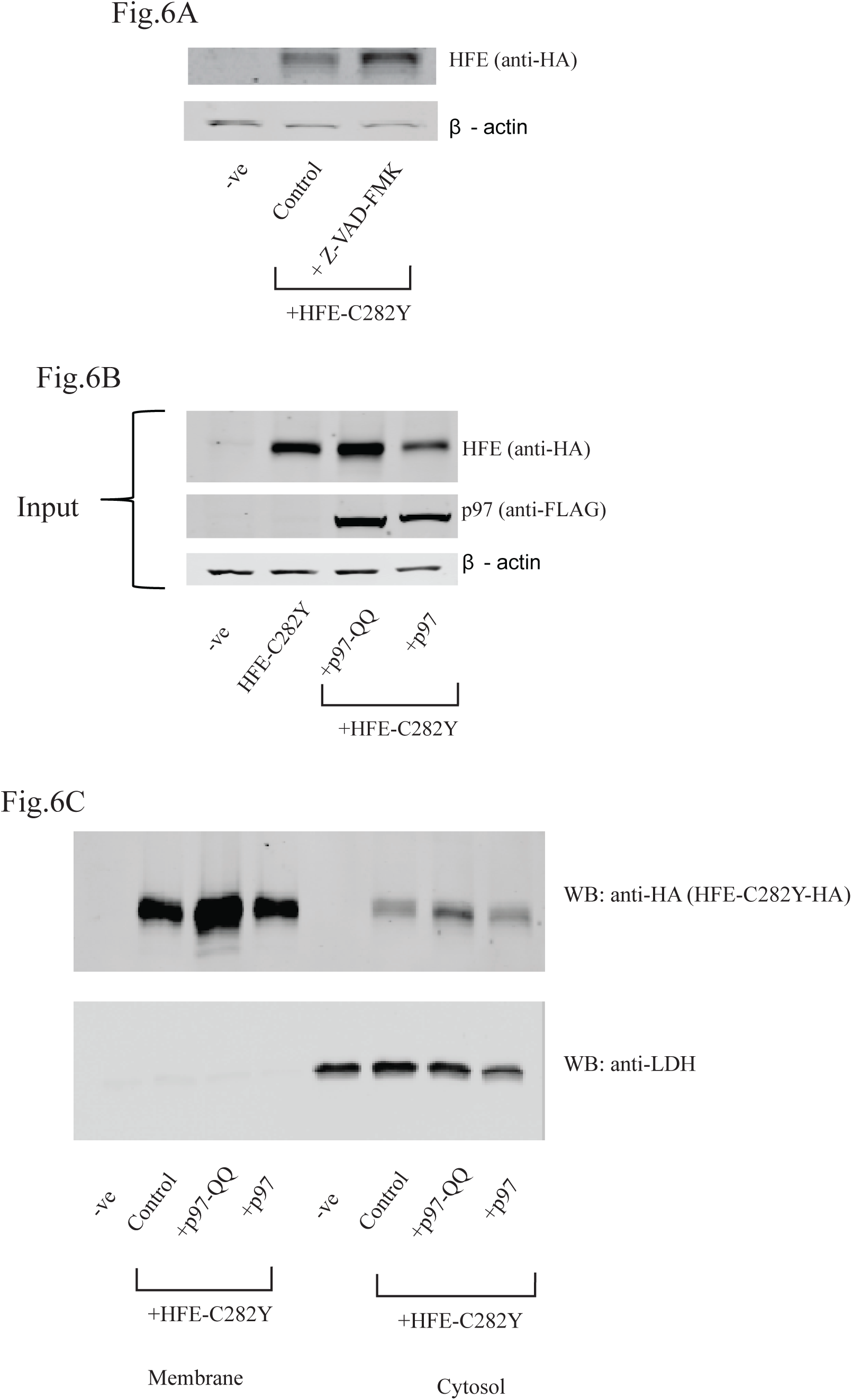
The steady state expression of HFE-C282Y in increased by PNGase inhibition and by a catalytically inactive form of p97. **A)** HEK293T cells were transfected with HFE-C282Y expression plasmid. Sixteen hours later, cells were treated with 100µM Z-VAD-fmk. Twenty-four hours later, the cells were harvested and HA-tagged protein expression was analyzed in anti-HA immunoblots. β-actin is shown as a loading control. **B)** HEK293T cells were transfected to express HFE-C282Y with either pEP7-FL empty vector, p97 or p97-QQ mutant. 36 hours post transfection; cells were resuspended in fractionation buffer, freeze-thawed and sonicated. A sample of the input was analysed on anti-FLAG/anti-HA western blot prior to ultracentrifugation. β-actin is shown as a loading control. **C)** Following ultracentrifugation, a sample of the cytosolic fraction and membrane pellet was analysed by anti-HA western blots. Western blot analysis of membrane and cytosolic fractions using an anti-lactate dehydrogenase (LDH) antibody confirmed little to no leakage between fractions.

### HFE-C282Y is a retrotranslocation substrate for p97

During proteasome targeting, proteins must be extracted from the membrane to the cytosol for their subsequent degradation. In mammals the p97 ATPase associates with co-factors to provide energy to move substrates from the ER membrane to the cytosol for proteasomal degradation. While p97 is abundantly a cytosolic protein, a significant fraction of the protein is associated with the ER membrane where, in association with its co-factors, it can interact with numerous substrates, including MHC class 1 heavy chain (30). While we show that HFE-C282Y undergoes deglycosylation and proteasomal degradation, it remains unclear what factors are involved in its membrane extraction. Given that p97 binds to MHC class 1 heavy chains and several ER-resident components including the HRD1 complex, an E3 ligase involved in the degradation of HFE-C282Y (31), we began to explore a role of p97 in HFE-C282Y extraction. In order to do this, HFE-C282Y was co-transfected with either pEP7-FL empty vector, p97 or mutant protein p97-QQ that is defective in ATP hydrolysis (30). As can be seen in Fig. 6B whole cell lysates co-transfected with p97 showed a decrease in the steady state expression of HFE-C282Y. However, co-transfecting with p97-QQ mutant had the opposite effect and led to an increase in HFE-C282Y expression.

To define more precisely a role of p97, subcellular fractionation was performed into two fractions: cytosolic and membrane fractions. HFE-C282Y was found in both membrane and cytosolic fractions, however, when co-transfected with p97-QQ, HFE-C282Y appeared to accumulate preferentially in the membrane-enriched fraction (Fig 6C). Endogenous p97 expression in our HEK293T model may account for the increase in cytosolic HFE-C282Y in the presence of the p97-QQ mutant. Western blot analysis of anti-lactate dehydrogenase (cytosolic protein) confirmed that there was little to no cytosolic contamination of the membrane fraction (Fig. 8C). The gross accumulation of membrane HFE-C282Y in the presence of p97-QQ suggests for the first time that p97 plays a role in the membrane extraction of HFE-C282Y.

## DISCUSSION

Glycosylation is one of the most common forms of post-translational modifications in eukaryotic cells. The repertoire of protein function dependent on glycosylation is vast and the corresponding consequence of deglycosylation of a protein can determine its fate (32, 33). In the case of HFE, glycosylation is a pre-requisite for successful trafficking through the secretory pathway and on to the cell surface where it acts to inhibit the cellular uptake of iron-loaded holo-transferrin (17). There are a number of links between N-linked glycosylation of proteins and iron metabolism. It has been described, for example, that the transferrin receptor 2 (TfR2) undergoes N-linked glycosylation at three sites; Asn 240, 339 and 754 (34). TfR2 is believed to interact with HFE and regulate hepcidin expression in response to holotransferrin levels. While N-glycosylation did not affect cell surface expression, deglycosylated TfR2 could not form disulfide bonds and was not stabilised by holotransferrin. Deglycosylated transferrin receptor 1 (TfR1) is also functionally compromised and displays reduced holotransferrin binding and reduced cell surface expression (35, 36). As another example, the transcription factor CREB-H, which activates the hepcidin promoter, requires N-linked glycosylation for proteolytic activation (37). While glycosylation may be important for the function of some iron regulatory proteins, this may not always be the case. The glycoprotein, Zip8 for example, which is an iron and zinc transporter, does not require glycosylation for transport (38). An increased understanding of protein N-linked glycosylation provides us with new insights into protein function therefore, and it is interesting how defects in regulation can lead to disease, including iron overload.

In our cell model we identified higher molecular weight Endo H resistant glycosylated forms of wild-type HFE. The fact that this higher molecular weight banding was also present in HFE-H63D expressing cells and was Endo H resistant suggest it is indicative of HFE that has correctly folded and exited the ER. We are not the first to recognise the higher molecular weight banding patterns of wild-type HFE. Rhodes et al described this form as ‘HFE high’, an endoglycosidase resistant but PNGase sensitive form (24). This group also established that ‘HFE high’ specifically is targeted for ubiquitination and lysosomal degradation at lysine residue K331 by the K5 ubiquitin ligase produced by Kaposi’s sarcoma-associated herpesvirus. The viral protein specifically targets ‘HFE high’, or as we propose, the glycosylated and trimmed form that has exited the ER. This targeted degradation blocks HFE transport to the cell surface leading to unregulated iron uptake and increased iron acquisition for the virus. This is in support of both proteasomal (31) and lysosomal (24) degradation pathways of HFE leading to the similar outcome of increased iron uptake.

In this study we investigated the glycosylation status of HFE-C282Y and its relevance for HFE-C282Y proteasomal degradation. Glycosylation or rather deglycosylation appears to be the important determinant in deciding the fate of the protein. While wild-type HFE displays a higher molecular weight banding that is not present in the mutant, the mutant protein, and to a lesser degree wild-type HFE, display lower molecular weight banding patterns. We established that the lower banding pattern was consistent with deglycosylated forms of the protein. Mutation of three asparagine residues Asn 110,130,234 rendered a glycosylation deficient form of the protein that was comparable in size with the band obtained from tunicamycin treatment. In addition, digestion with Endo H led to a complete loss of these lower molecular weight bands. Future glycoanalysis studies will be needed to address the question of whether the glycan moiety composition differs between wild-type and mutant HFE proteins. Differences in the carbohydrate composition has been reported between wild-type and mutant proteins (39) and so it is possible that the glycan decoration may vary, thereby potentially influencing protein function and lectin interactions.

A number of misfolded glycoproteins that are degraded from the ER appear as deglycosylated intermediates in the cytosol (40, 41). These intermediates are observed when the proteasome is blocked, suggesting that deglycosylation precedes proteasomal degradation. This is consistent with our results whereby proteasome inhibition leads to a partial increase in the glycosylated form of HFE-C282Y but the greatest increase is seen in the deglycosylated form of the protein. In addition to this evidence, computer modelling suggests that the N-linked oligosaccharide must be cleaved prior to proteasomal degradation in order to maintain the efficiency of the proteasome (27). Our results suggest that it is deglycosylated HFE-C282Y that is the target for proteasomal degradation. Furthermore, inhibition of the enzyme involved in deglycosylation, PNGase, led to a 1.9 fold increase in the glycosylated form of HFE-C282Y, indicating that deglycosylation is linked to degradation. Interestingly, the lower molecular weight deglycosylated forms are observed for the wild-type protein also, albeit at a lesser degree, suggesting at this early stage that the wild-type protein may also undergo proteasomal degradation.

For some proteins the processing state of the N-linked glycan structure is important. In particular, the removal of key mannose residues generates a structure recognized by EDEM1, which is involved in targeting glycoproteins for degradation. It is believed that the intricate step of deglycosylation acts as a signal for degradation and that removal of N-glycans and glycoprotein degradation are coupled events. In the present study, HFE-C282Y displays sensitivity to proteasome inhibition and UPR activation. Interestingly, glycosylation-deficient forms of the protein protect the protein from these stresses. Kim et al discovered that PNGase and Rad 23, a ubiquitin-binding protein, act in combination to facilitate the degradation of glycoproteins (42). This discovery shed some light on how ubiquitinated glycoproteins are transferred to the proteasome and showed that the PNGase-Rad 23 interaction is important for the degradation of a substrate. It remains a possibility that the HFE-C282Y glycosylation-deficient mutants evade recognition by the PNGase and Rad 23, thereby escaping their fate of proteasomal degradation.

From the outset, we were interested in the differential regulation of C282Y carbohydrate processing and what this means for the fate of the protein. For instance, is deglycosylated C282Y more susceptible to ER degradation? Pharmacological induction of the UPR via thapsigargin and DTT led to the accumulation of lower molecular weight deglycosylated bands suggesting UPR signalling promotes the process of deglycosylating HFE-C282Y, presumably to promote its degradation. An important mechanism of alleviating the ER stress induced by misfolded proteins is through UPR-mediated up-regulation of deglycosylation machinery (18, 21). Among these is EDEM1, which binds ERAD substrate glycoproteins following their release from calnexin (21). EDEM1 is a target of IRE1/XBP1 transcription, (42) leading to enhanced ERAD. In Figure 4D we propose that sXBP1 is associated with more efficient clearance of deglycosylated HFE-C282Y. Given the connection between EDEM1 and dislocation machinery (43), it is possible that overexpression of spliced XBP1 accelerates the proteasomal disposal of HFE-C282Y. Indeed, it has been reported that high EDEM1 upregulation during the UPR can even go as far as to by-pass the requirement of mannose trimming for glycoprotein degradation (44). Perhaps, under these conditions, the ER quality control bypasses the stringent glycosylation recognition steps and restores ER homeostasis as quickly as possible. Another glycoprotein processing enzyme stabilized upon UPR induction is ER mannosidase 1 (45). Unlike EDEM1, ER mannosidase 1 is not a transcriptional target of the UPR in mammalian cells (46). Instead, a functional partnership exists between EDEM1 and ER mannosidase 1 whereby EDEM1 suppresses the proteolytic downregulation of ER mannosidase 1 (45). Thus in addition to the upregulation of ER degradation machinery, the cell utilizes these mechanisms to accelerate glycoprotein ERAD during UPR.

The targeting of proteasomal substrates must be coupled with ERAD and their ER extraction. Up until now it was unknown how HFE C282Y was extracted from the ER membrane prior to proteasomal degradation. The main protein attributed with membrane extraction is p97 (47). Co-transfection of HFE-C282Y with p97 and a mutant form of the protein led to decreases and increases in the steady state expression of HFE-C282Y, respectively (Fig.6B and Fig.6C). The increase in steady state expression can be seen in the whole cell lysate but the greatest comparative increase is in the membrane-associated form of HFE-C282Y. Thus, by disrupting the function of p97 we can accumulate HFE-C282Y in the cell membrane and therefore prevent its proteasomal degradation. It is now documented that p97 and PNGase interact via the PUB domain of PNGase (48, 49). Furthermore, p97 and the putative retro-translocation pore component Derlin-1 have been shown to interact with PNGase (50), raising the possibility that the deglycosylating activity of PNGase is closely associated with the retrotranslocation of glycosylated ERAD substrates and transfer to the proteasome via Rad23.

Our combined results highlight the role of de-glycosylation in regulating the steady state levels of the misfolding HFE-C282Y mutant protein, and emphasise the coupling of de-glycosylation and retrotranslocation for proteasomal degradation.

## ACKNOWLEDGEMENTS

L.A.F. was supported by an Irish Research Council PhD student fellowship. We wish to thank T.M.Wac for useful suggestions.

